# Super-resolution imaging of flat-mounted whole mouse retinal pigment epithelium using single-molecule localization microscopy

**DOI:** 10.64898/2026.12.10.773053

**Authors:** Xingyue Hao, Benjamin Brenner, Hao F. Zhang

## Abstract

Applications of single-molecule localization microscopy (SMLM) in ophthalmic research have been limited to individual cells, and effective staining protocols SMLM on tissue samples are lacking. We present the first optimized protocol for imaging flat-mounted whole mouse retinal pigment epithelium (RPE) using SMLM. We focused on immunofluorescence staining of selected intracellular targets, including microtubules, actin fibers, mitochondria, tight junctions, and histones, and optimized protocols for β-Tubulin, phalloidin, TOMM20, ZO-1, and histone H3K27me3 in the RPE cells. Compared with confocal microscopy, SMLM improved effective image resolution from 618-1125 nm to 19-40 nm across all targets, enabling visualization of nanoscale RPE architecture that was previously unresolved. These results establish a practical workflow for super-resolution imaging of intact RPE tissue, setting the stage for future investigations of RPE-related diseases.

## 1. Introduction

The retinal pigment epithelium (RPE) is a specialized monolayer of cells that plays a central role in maintaining and supporting photoreceptors^1^. Located between the neural retina and the choroid, the RPE serves as the outer blood-retinal barrier and facilitates the transport of nutrients, ions, and growth factors from the blood to photoreceptors^2^. The RPE also supports photoreceptor renewal through the phagocytosis of shed photoreceptor segments^2,3^. Consequently, RPE dysfunction has been implicated in numerous retinal diseases, most notably age-related macular degeneration (AMD)^1,3,4^.

AMD is a leading cause of irreversible vision loss in the aging population and is characterized by progressive degeneration of the outer retina and RPE^5^. Although its full pathogenesis remains unclear, growing evidence suggests that nanoscale alterations in RPE intracellular organization contribute to overt cellular degeneration in AMD^3,6^. Notably, mitochondrial dysfunction has emerged as a major contributor to AMD pathogenesis, promoting oxidative stress, impaired cellular bioenergetics, lipofuscin accumulation, and photoreceptor degeneration^6^. However, mitochondrial dysfunction is only one of the many structural and molecular alterations that occur in the RPE during aging and disease.

Several additional RPE structures have been linked to AMD progression, as shown in Fig. 1. F-actin forms a highly interconnected skeletal network that regulates cell morphology, mechanical stability, and phagocytic activity, with disruptions in actin organization correlated with reduced RPE function^7^. Tight junction-associated proteins, such as zonula occludens-1 (ZO-1), are critical for maintaining epithelial barrier integrity and cell-cell adhesion. At the same time, microtubules, composed of α/β-tubulin heterodimers, are essential for intracellular organization and transport, and disruptions in both structures are associated with RPE dysfunction^8^. Epigenetic regulation contributes to retinal cell identity and function and, as such, plays a significant role in AMD. Importantly, altered distributions of repressive chromatin marks, such as H3K27me3, have been shown to prevent retinal tissue regeneration^9^. Understanding how these structures change during aging and disease requires imaging techniques that can visualize cellular architecture at the nanoscale.

**Figure 1:**
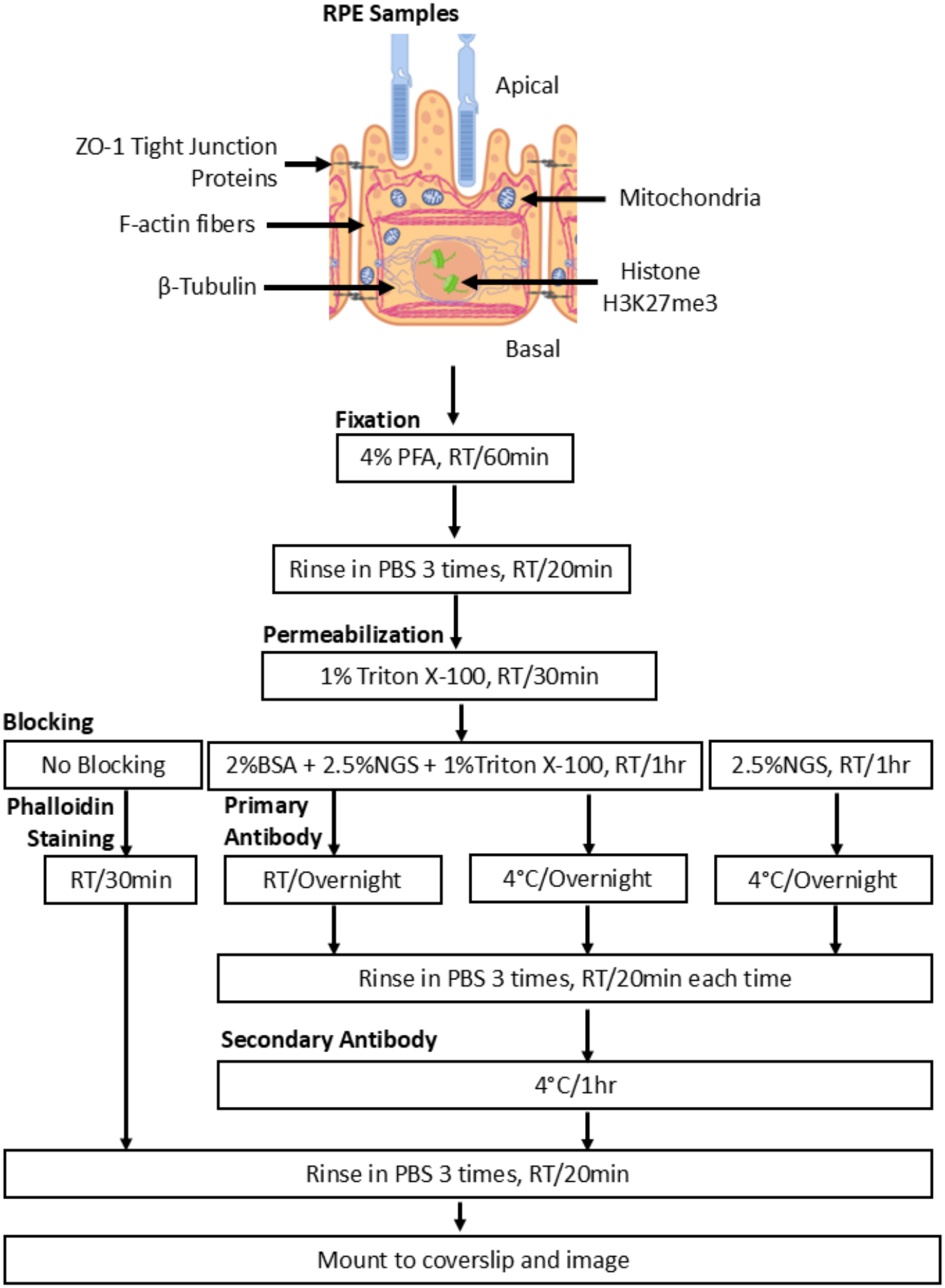
Morphology of the RPE tissue monolayer with antibody targets labeled and workflow for optimizing staining protocols.

Immunofluorescence microscopy has long been used to investigate intracellular structures and pathological remodeling within the retina. However, conventional imaging modalities, such as epifluorescence and confocal microscopy, are fundamentally constrained by the optical diffraction limit, restricting lateral resolution to at most 200 nm^10^. While this spatial resolution suffices for imaging larger cellular features, it often falls short of resolving nanoscale structural changes in organelles and protein assemblies, limiting quantitative characterization of disease-associated alterations in morphology and organization^11^.

Single-molecule localization microscopy (SMLM) achieves spatial resolution well beyond the optical diffraction limit, enabling visualization of pathologically significant molecular events, structures, and previously unseen interactions^10^. Through stochastic photoswitching and computational localization of single fluorophores, SMLM reconstructs biological structures at a higher resolution than conventional microscopy. Furthermore, novel SMLM implementations can achieve three-dimensional imaging with nanoscopic resolution in both the lateral and axial directions^12^. For example, adding a cylindrical lens in the fluorescence detection path elliptically distorts the fluorophore shape based on the axial relationship between the fluorescence emitter and the lens’s focal plane, allowing extraction of the emitter’s depth position^13^.

SMLM has been invaluable for nanoscale imaging in cultured cells. However, tissue thickness, autofluorescence, and labeling challenges still limit its application to intact ocular tissues^14^. Imaging biological tissues has become increasingly desirable in investigating molecular-level alterations in individual cells within their local physiological environments and cell-to-cell interactions within native tissue^15^. Notably, cultured RPE cells differ from native tissue because they lack direct interaction with photoreceptors on the RPE apical surface, exhibit altered expression of RPE-specific markers, and synthesize new cytoskeletal proteins^8^. However, tissue imaging poses significant challenges compared with cultured cells. These challenges are particularly pronounced in thicker tissue sections, as tissue samples contain a wide array of extracellular proteins within the extracellular matrix (ECM) that are not easily replicated in cellular cultures^16^. Autofluorescence from ECM structures can also increase background fluorescence and thus noise, obscuring emission from extrinsic photoswitchable dyes.

Previous efforts have relied on ultra-thin tissue sectioning to improve imaging quality^17,18^. However, ultrathin sections capture only a small fraction of the native RPE thickness and drastically limit the number of fluorophore targets that can be used, because heavy-metal labels are required to preserve fluorescence after embedding^19,20^. In contrast, flat-mounted whole RPE preserves both native cellular morphology and spatial relationships across the tissue. This approach is especially important because studies of whole-mount RPE sections have found that RPE subpopulations exist throughout the RPE layer and exhibit different susceptibilities to disease, underscoring the need for imaging strategies that maintain tissue-level organization while visualizing intracellular structures at the nanoscale^21^.

In this work, we applied SMLM to image flat-mounted whole mouse RPE across multiple intracellular and intercellular targets. We established and validated an experimental workflow that enables super-resolution imaging of cytoskeletal structures, mitochondria, tight junctions, and chromatin-associated markers within intact RPE tissue. Using this approach, we acquired SMLM images of F-actin fibers and histone marks, and 3D SMLM images of tubulin, mitochondria, and tight junction proteins within flat-mounted RPE, demonstrating SMLM’s advantages over conventional confocal microscopy. These results establish a practical, optimized protocol for investigating RPE biology in native tissue and provide a foundation for future investigations of RPE aging, AMD, and other retinal disorders.

## 2. Materials & Methods

### 2.1 Imaging system setup

The schematic for our 3D SMLM system is shown in Fig. S1A. Light from a continuous-wave laser (647 nm; 2RU-VFL-P-1000-647-B1R, MPB Communications Inc.) first passed through a band-pass filter (BPF; FF01-642/10-25, Semrock) at the back focal plane of an inverted microscope body (Ti2, Nikon). The excitation beam was then reflected by a dichroic mirror (DM; FF649-Di01-25×36, Semrock) and focused onto the sample through a 100× objective lens (OBJ.; CFI SR HP Apochromat TIRF 100XC, Nikon) to induce fluorescence. Emitted fluorescence photons were collected through the same objective and passed through a telescoping lens (TL, 200-mm focal length) and reflected onto a mirror (M) into a long-pass filter (LPF; BLP01-647R-25, Semrock). The emitted photons then passed through a cylindrical lens (CL, 200-mm focal length), introducing astigmatism to each PSF for 3D localization, followed by two relay lenses (L1 and L2, 100-nm focal lengths) before detection by an electron-multiplying charge-coupled device (EMCCD; iXon Ultra 897).

### 2.2 Axial calibration

Fig. S1B illustrates the astigmatism-induced changes in PSF shape as a function of axial position. The PSF is unchanged at the focal plane but elongates along the x-axis below the focal plane and along the y-axis above it. We used these elongations to generate a calibration curve relating emitter depth to PSF geometry. We diluted red fluorescent nanospheres (F8807, Thermo Fisher; 2% solid stock solution) in a 1:100 dilution series and plated them onto 8-well chamber plates matching the thickness of the RPE imaging slides. We scanned a total axial range from −1 μm to +1 μm relative to the focal plane in 20-nm increments. We used maximum likelihood estimation to fit an anisotropic 2D Gaussian to the nanospheres in each frame^11^. We plotted calibration curves of the Gaussian sigmas in the x- and y-directions as a function of the nanosphere’s axial position relative to the objective lens, which are shown in Fig. S1C in red and blue, respectively.

### 2.3 Mouse RPE harvesting

We used wild-type adult albino C57BL/6 mice aged 8 to 16 weeks and weighing 22 to 34 grams. Albino mice were selected because melanin pigmentation in wild-type RPE caused laser-induced cell ablation at the excitation power required to induce stochastic fluorescence blinking. We housed mice at the Center for Comparative Medicine at Northwestern University under normal lighting conditions with a 12-h on/12-h off cycle, and we monitored eye health to exclude keratolysis, neovascularization, and anterior chamber infection. Once mouse health was confirmed, we anesthetized them via intraperitoneal injection (10 mL/kg body weight) of a ketamine/xylazine cocktail (ketamine: 11.45 mg/mL; xylazine: 1.7 mg/mL in saline). After anesthetization, mice were euthanized via cervical dislocation, and both eyes were enucleated. To isolate the RPE layer, we made a small puncture in each globe before fixing it in 4% paraformaldehyde for 60 minutes at room temperature. Following fixation, we removed the sclera and residual optic nerve segments from the fixed eyeball. We used ophthalmic corneal scissors to excise the cornea and remove the lens. We made four radial incisions to create four separate RPE sections for imaging. We then removed the neural retina using forceps, yielding four RPE flat mounts per eye.

### 2.4 Target proteins and antibodies

We stained and optimized protocols for five targets, F-actin, ZO-1, β-Tubulin, TOMM20, and H3K27me3, as shown in Fig. 1. These targets were chosen to visualize cytoskeletal organization, tight-junction architecture, mitochondrial morphology, and chromatin-associated histone modification within the RPE. Table 1 lists the host species for each primary IgG antibody along with the labeling reagent. We used rabbit primary IgG antibodies against ZO-1, β-tubulin, TOMM20, and H3K27me3. We then prepared a secondary anti-rabbit antibody conjugated to Alexa Fluor 647 via an N-hydroxysuccinimide (NHS) ester coupling reaction for fluorescence^22^. F-actin was labeled directly using AF657-conjugated phalloidin and therefore did not require secondary antibody labeling.

**Table 1.** List of Target Structures and Final Concentrations.

| Target Structure | Labeling Reagent/ Host Species | Vendor | Catalog Number | Confocal Concentration | Optimized Concentration |
|---|---|---|---|---|---|
| ZO-1 | Rabbit | Thermo Fisher | PIMA3391A64 | 10 µg/mL<sup>26</sup> | 5 µg/mL |
| F-actin | Phalloidin | Thermo Fisher | A22287 | 1 µg/mL<sup>24</sup> | 0.5 µg/mL |
| β-Tubulin | Rabbit | Thermo Fisher | PA5-16863 | 0.9 µg/mL<sup>24</sup> | 0.36 µg/mL |
| TOMM20 | Rabbit | Thermo Fisher | HPA11562 | 19.3 µg/mL<sup>27</sup> | 7.72 µg/mL |
| H3K27me3 | Rabbit | Thermo Fisher | AB134212 | 2 µg/mL<sup>28</sup> | 0.5 µg/mL |

### 2.5 Immunofluorescence staining protocol of flat-mounted RPE

Figure 1 shows the immunofluorescence staining protocol. Following fixation, RPE flat-mounts were washed three times in PBS for 20 minutes each and permeabilized with 1% Triton X-100 for 30 minutes. Tissues were then blocked with either blocking buffer 1 (2% bovine serum albumin (BSA), 2.5% normal goat serum (NGS), and 1% Triton X-100 in PBS) or blocking buffer 2 (2.5% NGS in PBS) for 1 hour at room temperature. After blocking, primary antibodies were diluted in blocking buffer to the final optimized concentrations shown in Table 1. Samples were incubated in the primary antibody solution overnight at room temperature or 4 °C, depending on the experimental condition. The following day, samples were then washed three times in PBS for 20 minutes each and incubated with secondary antibodies in blocking solution for 1 hour at 4 °C. After three additional PBS washes (20 min each), samples were mounted onto a rectangular No. 1.5 coverslip (22 mm × 60 mm) with the RPE flattened and facing downward. We secured flat mounts in a coverslip-based imaging chamber, filled it with imaging buffer, and sealed it with black nail polish.

### 2.6 Image acquisition and data processing

The imaging buffer solution consisted of 50 mM Tris (pH = 8.0), 10 mM NaCl, 0.5 mg/mL glucose oxidase (Sigma, G2133), 2000 U/mL catalase (Sigma, C30), 10% (w/v) D-glucose, and 100 mM cysteamine. We imaged samples with a 20×40 μm^2^ FOV at a laser power density of 0.15 kW/cm^2^. For each acquisition, we recorded 10,000 frames with a 20-ms exposure time. Each field of view typically contained one to two RPE cells, and a total of 10 cells were imaged per experiment, with samples replaced every 2 hours to avoid photobleaching. We processed our images with the ImageJ plugin ThunderSTORM^23^, which localizes astigmatic PSFs by fitting a 2D ellipsoid Gaussian to each PSF using the maximum likelihood function. We selected the B-spline image filter, a peak-intensity threshold of 1.2 standard deviations with 8-neighborhood connectivity, and a fitting radius of 3 pixels. For the ThunderSTORM camera setup, we used a pixel size of 160 nm and an EM camera gain of 100, matching our system’s EMCCD specifications.

## 3. Results

We first tested several previously reported RPE staining protocols for conventional fluorescence microscopy, varying both antibody dilution and incubation conditions to optimize for SMLM imaging^24–26^. We followed existing confocal immunofluorescence protocols to image ZO-1, β-Tubulin, H3K27me3, phalloidin, and TOMM20, with these original concentrations listed in Table 1.

Because SMLM relies on localizing individual photo-switching fluorophores, we found that labeling densities acceptable for confocal microscopy cause excessive PSF overlap and reduced localization precision in super-resolution reconstructions due to the abundance of emitters^29^. We optimized the immunostaining protocol by serially diluting antibodies and comparing Fourier Ring Correlation analysis results for each dilution until we reached the optimal concentrations. We also compared blocking solutions and incubation temperature, as shown in Fig. 1. Previous reports have found that certain targets, such as TOMM20 and β-Tubulin, require incubation at 4°C. In contrast, others, such as ZO-1, can be incubated at either 4°C or room temperature^24–26^. Therefore, we evaluated antibody concentration, blocking conditions, and incubation parameters for each cellular target.

To quantify the effect of protocol modifications on image quality, we performed Fourier ring correlation (FRC) analysis using the established 1/7 threshold criterion^30,31^. Figure 2 shows how changes in blocking solution and antibody concentration affected the resultant image quality of β-Tubulin. Figure 2A shows SMLM imaging results of β-Tubulin in RPE cells using a conventional confocal antibody concentration of 0.9 µg/mL and blocking buffer 1. Fig. 2B shows the results of lowering the antibody concentration from 0.9 µg/mL to 0.36 µg/mL. Fig. 2C shows the final optimized protocol using both blocking buffer 2 and the lower antibody concentration (0.36 µg/mL)^24^. Figs. 2A-2C show the FOVs used for FRC analysis, with the resultant FRC curve shown in Fig. 2G and the cutoff threshold shown in red. Using the conventional confocal microscopy protocol, the cutoff resolution was 41 nm. Reducing the antibody concentration to 0.36 µg/mL improved the cutoff resolution to 23 nm, suggesting that high labeling density was degrading localization performance. This difference is also apparent when comparing the two reconstructions. Fig. 2D shows that only larger microtubule structures appeared in the 0.9 µg/mL labeling condition, whereas Fig. 2E shows additional microtubule structures.

**Figure 2:**
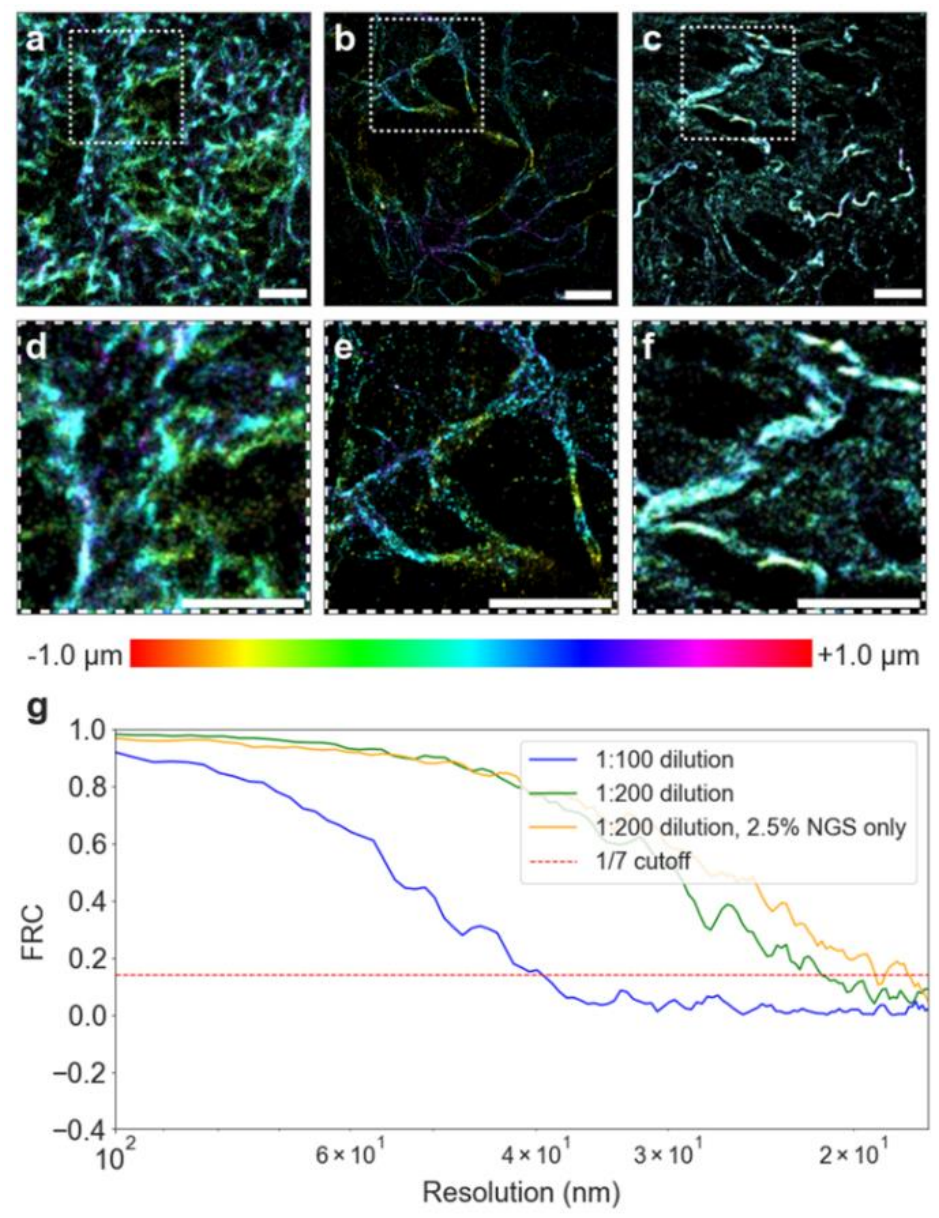
Comparing the quality of β-Tubulin staining in images using (a) 2% BSA + 2.5% NGS + 1% Triton X-100 blocking solution incubated with a 1:100 primary antibody overnight at 4°C, (b) 2% BSA + 2.5% NGS + 1% Triton X-100 blocking solution incubated with a 1:200 primary antibody overnight at 4°C, and (c) 2.5% NGS blocking solution incubated with a 1:200 primary antibody overnight at 4°C, with (d), (e), and (f) with the magnified views of the ROIs highlighted in blue in (a), (b), and (c) respectively, along with color bar denoting the z-position. Scale bars, 5 µm. (g) FRC analysis was performed using magnified ROIs, with a 1/7 resolution cutoff labeled in red.

We further improved the results by modifying the blocking buffer. When we changed the blocking buffer to 2.5% NGS only, the cutoff resolution improved to 19 nm. These changes are shown in Figs. 2C and 2F. In contrast to Figs. 2D and 2E, where microtubule structures are poorly resolved, modifying both antibody concentration and blocking solution greatly increased image resolution; Fig. 2F shows that we can now resolve how microtubules possibly intersect with one another, which was previously unresolved in Figs. 2D and 2E. Fig. 2G reports the FRC curves for each antibody concentration and blocking-buffer combination and shows that reducing antibody and blocking-solution concentrations systematically improved image resolution to 19 nm.

We further compared TOMM20-labeled mitochondria imaged using confocal microscopy and 3D SMLM. Fig. 3A shows a 3D confocal image of TOMM20-labeled mitochondria, and Fig. 3B shows the same labeling using SMLM, where the color bar highlights the relative z-position with respect to the focal plane. For analysis, we matched FOV sizes between the two images by using the highlighted regions in Figs. 3A and 3B, which are magnified in Figs. 3C and 3E, respectively. To compare depth profiles between the two images, we took an XZ-cross-section of a single mitochondrion from each image. The yellow dot in Fig. 3C highlights the mitochondrion used for the XZ-cross-section shown in Fig. 3D, and its SMLM equivalents are shown in Figs. 3E and 3F, respectively.

**Figure 3:**
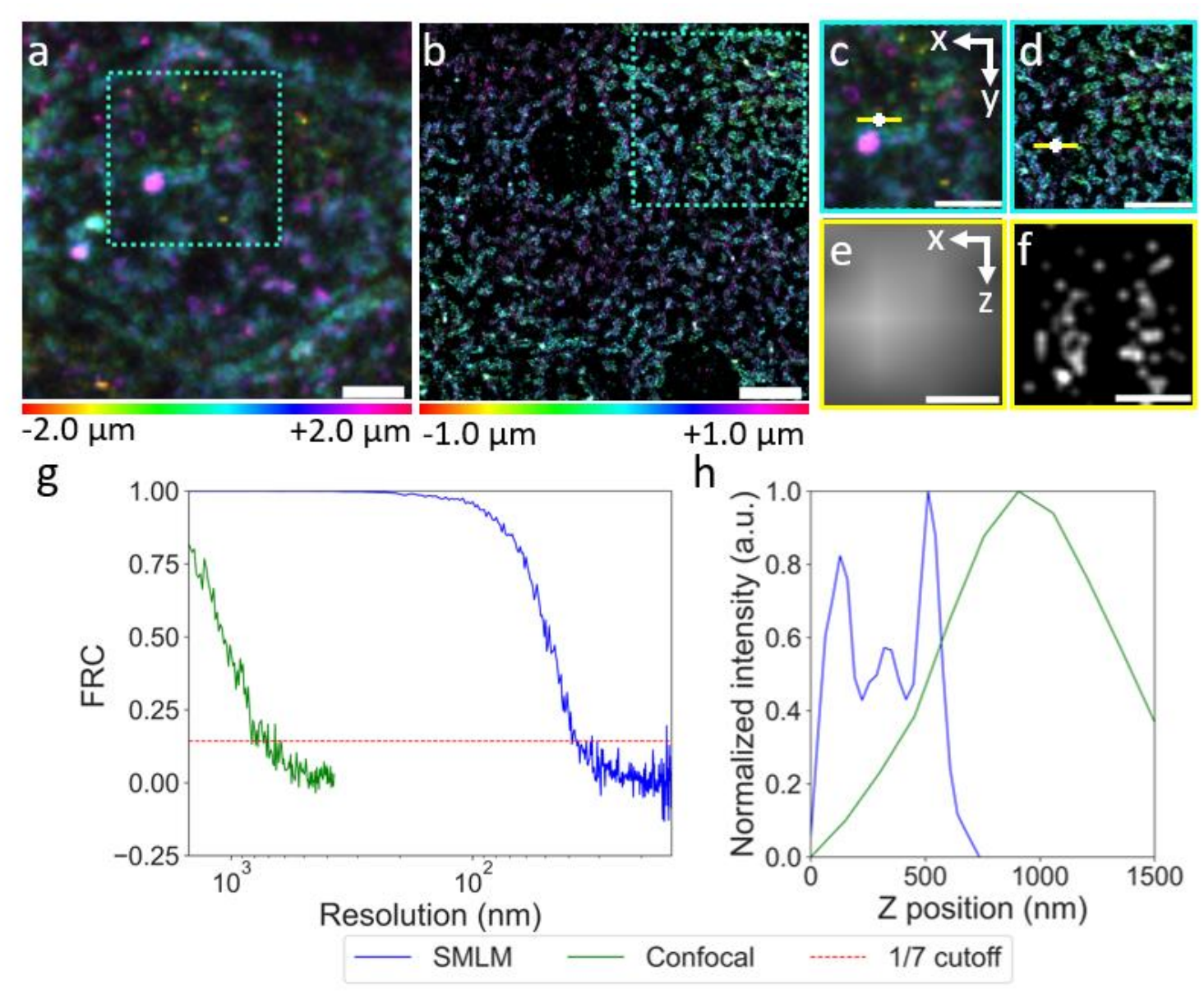
Comparison between (a) a pseud-colored confocal image of mitochondria stained with TOMM20 in RPE cells and (b) a pseudo-colored 3D SMLM image of the same staining with a color bar to indicate z-position. Scale bars: 5 µm; (c) Magnified view of the area highlighted in panel (a) with a 5 µm scale bar; (d) Magnified view of the area in panel b with 5 µm scale bar; (e) mitochondrial XZ-cross section from the position highlighted in yellow in panel (c) with a 500 nm scale bar; (f) mitochondrial XZ-cross section from the using position in panel e highlighted in yellow with a 500 nm scale bar; (g) FRC analysis results comparing panels (c) and (e); (h) depth profiles from positions highlighted by the white cross in panel (c) and white cross in panel (d), respectively.

We then performed FRC analysis, with the results shown in Fig. 3G. Here, we find that the cutoff resolution for the confocal image is 1,125 nm, while the SMLM image has a cutoff resolution of 38 nm. Beyond this quantitative improvement, 3D-SMLM also revealed structural information inaccessible with confocal microscopy. As shown in Fig. 3D, confocal microscopy cannot clearly resolve the hollow structure of the mitochondrial outer membrane axially. In contrast, the SMLM XZ cross-section shown in Fig. 3F clearly resolves the intensity difference between the mitochondrial outer membrane and its hollow interior, consistent with previous reports of TOMM20 labeling^11^. Fig. 3H depicts the depth profiles of the two mitochondrial cross-sections shown in Figs. 3D and 3F. This depth-profile analysis further demonstrates the advantages of 3D-SMLM over confocal microscopy, as the confocal depth profile shows a single peak, indicating that we could not resolve differences in signal intensity as we passed through the apical and basal sides of the mitochondrial membrane. The 3D-SMLM depth profile clearly shows two large, distinct peaks spaced 700 nm apart, corresponding to the mitochondrial membrane in previously published reports^32^. Previous 3D electron microscopy studies of RPE tissue show that mitochondrial axial thickness typically ranges from 700 to 1000 nm in RPE cells^32^, which agrees with our SMLM measurements. However, when taking the Full Width at Half Maximum of the confocal depth profile, we calculated a mitochondrial axial thickness over 1200 nm, which is significantly larger than the stated range.

Optimization experiments across all targets revealed that SMLM required lower labeling densities than the conventional confocal protocol, as listed in Table 1. Additionally, overnight incubation at 4 °C produced the highest-quality images for all antibody-based labels, whereas phalloidin staining produced comparable image quality after a shorter room-temperature incubation. After optimizing protocols, we performed further FRC analysis comparing confocal and SMLM images for all five targets, with results summarized in Table 2 and graphs shown in Fig. S2. Across every target examined, SMLM produced substantially higher effective resolution than confocal microscopy, improving image resolution from 618-1124 nm to 19-40 nm. For ZO-1 imaging, the confocal microscopy cutoff resolution was 975 nm, while the SMLM cutoff resolution was 40 nm.

**Table 2.** FRC Analysis of Target Structures.

| Target Protein | SMLM Resolution (nm) | Confocal Resolution (nm) |
|---|---|---|
| ZO-1 | 40 | 975 |
| Phalloidin | 20 | 625 |
| β-Tubulin | 19 | 864 |
| TOMM20 | 38 | 1124 |
| H3K27me3 | 24 | 618 |

The optimized labeling protocols enabled nanoscale-resolution visualizations of all five selected targets within intact RPE tissue, as shown in Fig. 4. The depth profiles for all five targets were also calculated using ImageJ’s z-axis profiler function and are presented in Fig. S3. For ZO-1, the confocal microscopy image resolved the overall cell-cell boundary architecture, as seen in Fig. 4A1, whereas 3D SMLM resolved individual localizations along the junctional network, revealing variations in axial position across the curved RPE surface, as seen in Fig. 4A2. The magnified view in Fig. 4A3 shows this further, as the 3D SMLM image resolves both the spatial and axial positions of individual ZO-1-associated localizations, which otherwise overlapped in the confocal image.

**Figure 4:**
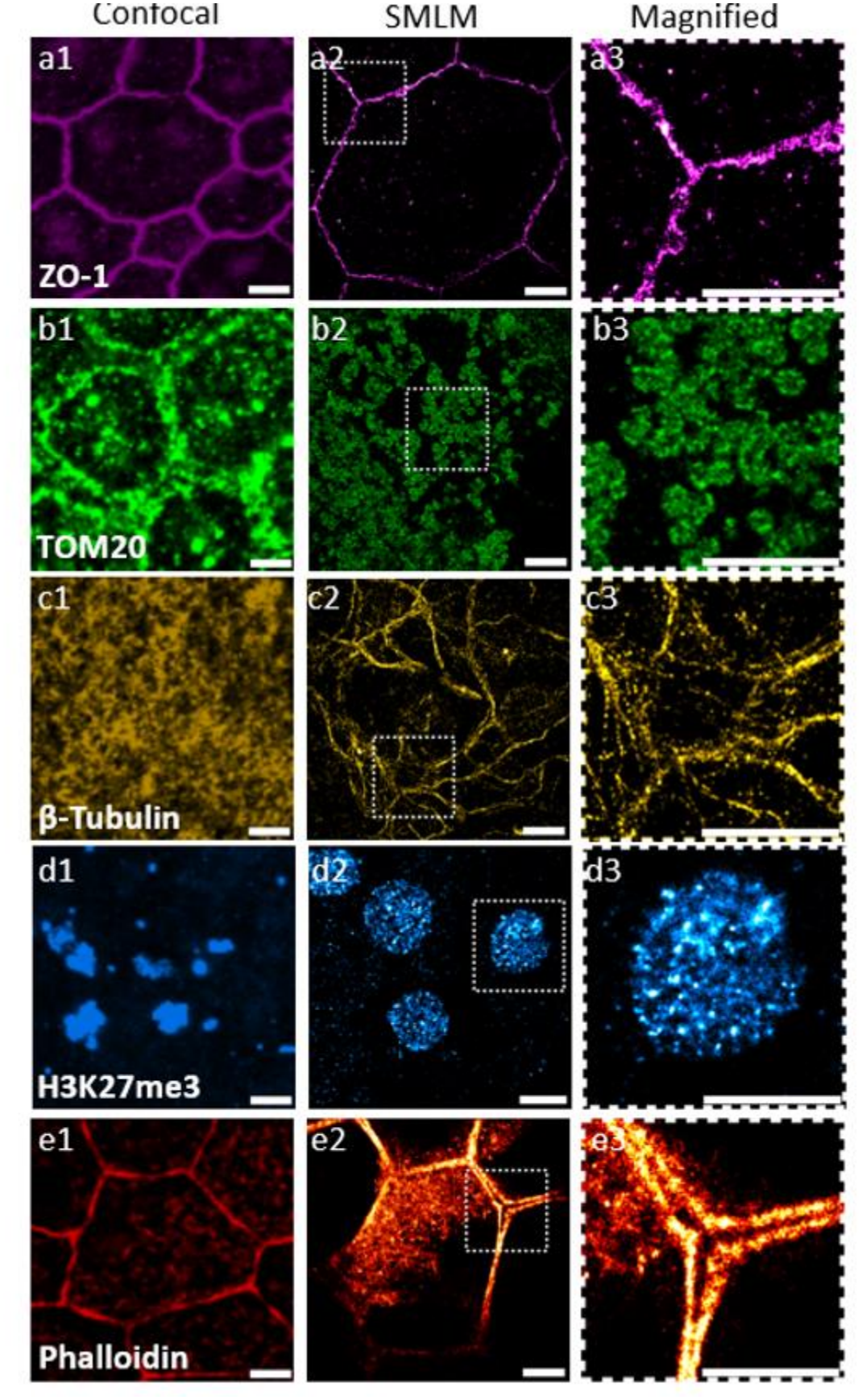
Comparison of the quality of (a1)-(e1) confocal images and (a2)-(e2) SMLM images of epithelial cells in a flat-mounted whole mouse RPE stained with ZO-1, TOMM20, H3K27me3, β-Tubulin, and phalloidin, respectively, with (a3)-(e3) magnified images to visualizae the nanoscopic structures of each target better. Scale bars, 5 µm. All images are pseudo-colored for better visualization.

TOMM20-labeled mitochondria imaged by 3D SMLM exhibited improved localization separation compared with confocal microscopy. Mitochondria in Fig. 4B1 are overlapping, with little to distinguish true mitochondrial signal from the RPE boundary architecture. In contrast, Fig. 4B2 shows a much clearer separation between individual mitochondria.

SMLM imaging showed an interconnected three-dimensional microtubule network throughout the RPE layer, with individual microtubules resolved much more clearly than in its confocal counterpart, as seen in Figs. 4C1 and 4C2. Variations in localization color indicate changes in axial position, as shown by the color map, suggesting that distinct microtubule segments occupied different depths within the tissue, as confirmed by the depth-profile analysis in Fig. S31. Similarly, H3K27me3 imaging revealed punctate chromatin-associated structures within individual nuclei that confocal microscopy did not resolve. Figure 4D1 shows significant blurring due to overlapping photostable emitters. By comparison, the SMLM image in Fig. 4D2 shows individual histone modification sites and resolves the intranuclear fluorescence distribution much more clearly than in Fig. 4D1.

F-actin imaging demonstrated fine-scale organization of the cortical actin network previously unseen in confocal images. In particular, the confocal image in Fig. 4E1 fails to visualize regions of reduced actin density occupied by tight junctions, whereas the SMLM image in Fig. 4E2 clearly resolves these gaps.

## 4. Discussion

Our results show that successful SMLM in intact RPE tissue requires substantial changes to conventional fluorescence microscopy immunostaining protocols. While confocal microscopy protocols prioritize strong photostable fluorescence signal, SMLM requires sparse activation of individual emitters to avoid localization ambiguity and minimize autofluorescence^33^. As such, staining protocols that would normally work for conventional microscopy must be modified for SMLM imaging.

The key factor affecting image quality was labeling density. We found that primary antibody concentrations commonly used for confocal microscopy produced fluorophore densities high enough to increase overlap between active emitters, reducing localization precision and reconstruction quality. We had to reduce antibody concentrations by more than half, on average, for all targets, with the largest change in H3K27me3: the suggested confocal concentration was 2 µg/mL, and the final SMLM concentration was 0.5 µg/mL to achieve optimal blinking behavior. These observations agree with previous reports showing that excessive labeling negatively affects single-molecule localization accuracy and reduces image resolution^34^.

Antibody incubation conditions also influence image quality. Antibody-based labeling produced the highest-resolution reconstructions after overnight incubation at 4°C, whereas phalloidin staining produced comparable results after only 30 min of incubation at room temperature. This difference reflects phalloidin’s binding mechanism. Unlike antibody-dye conjugates, fluorescently conjugated phalloidin is toxic to living cells, has a high binding affinity for F-actin and notably stabilizes actin filaments, making it ideal for labeling fixed cells^35^. This means phalloidin can label F-actin directly rather than relying on a secondary labeling system and therefore requires less incubation time to spread diffusely throughout the tissue compared with conventional antibody staining.

This optimized workflow extends beyond protocol development. The resulting SMLM images revealed structural features of biologically relevant targets that conventional confocal microscopy could not resolve. Using whole-mount RPE tissue, rather than isolated RPE cell cultures, retained native tissue architecture that is otherwise altered in traditional cell culture. Three-dimensional ZO-1 imaging resolved the spatial organization of tight junction-associated protein throughout the RPE monolayer, while TOMM20 imaging enabled visualization of outer mitochondrial membrane morphology with high axial resolution. Similarly, β-Tubulin imaging resolved fine microtubule organization across multiple depths within the tissue, and H3K27me3 imaging resolved the spatial organization of chromatin-associated histone modifications within individual nuclei. Together, these observations demonstrate SMLM’s ability to characterize intracellular and intercellular structures within intact RPE tissue at nanoscale resolution.

The successful application of SMLM to flat-mounted whole RPE tissue also lays out the foundation for future work. Unlike cultured cells, which exhibit altered morphology, cytoskeletal organization, and protein-expression profiles relative to native tissue environments, intact tissue preserves native intercellular and intracellular structures; when combined with SMLM imaging, this enables a new platform for investigating nanoscale structural organization and disease-associated remodeling within the RPE.

We also identified several areas of future improvement. First, imaging was limited to albino mice because melanin pigmentation in wild-type tissue caused significant ablation under the excitation conditions required for photoswitching. Although we initially attempted tissue bleaching, hydrogen peroxide rapidly degraded intracellular structures. Future optimization of bleaching protocols, combined with adjustments in excitation intensity, may facilitate imaging of pigmented RPE tissue. Second, the current study focused exclusively on single-color imaging, using only AF647-based labels. Spectroscopic SMLM imaging techniques, which simultaneously capture both the location and spectra of single molecules, may provide an avenue for simultaneous multi-color imaging of subcellular structures within the RPE monolayer^36^. Combining AF647 with additional spectrally distinct far-red fluorophores could visualize interactions between multiple subcellular structures within the whole-mount RPE.

Finally, imaging speed remains a practical limitation of SMLM. Acquiring a single high-quality SMLM reconstruction typically requires 5-10 minutes of recording and covers only a small field of view containing one or two cells. Imaging larger tissue regions by combining multiple FOVs requires extended imaging sessions, during which photobleaching can occur, and imaging buffers must be refreshed periodically to maintain optimal photoswitching dynamics. To this end, DNA-PAINT has emerged as a promising alternative to conventional SMLM imaging, as DNA-PAINT’s use of transiently bound short dye-labeled oligonucleotides provides a unique alternative to the blinking of photoswitchable dyes in conventional SMLM, which can be imaged for longer without photobleaching or needing to refresh the imaging buffer^37^.

## 5. Conclusion

We optimized immunofluorescence staining protocols for ZO-1, phalloidin, H3K27me3, TOMM20, and β-Tubulin within flat-mount RPE tissues for SMLM. By systematically optimizing antibody concentrations, blocking conditions, and incubation parameters, we established robust immunostaining protocols that produced high-resolution SMLM images of intact albino RPE samples.

Using these optimized protocols, we visualized nanoscale intracellular and intercellular structures within whole-mount RPE tissue, including tight junctions, cytoskeletal networks, and chromatin-associated histone modifications. The improved spatial and axial resolution provided by SMLM enabled visualization of nanoscale structural features not resolved by conventional confocal microscopy, including the spatial relationship between F-actin filaments and ZO-1 tight junctions, the organization of mitochondrial membranes, and the three-dimensional connectivity of microtubule networks within RPE tissue.

Our study demonstrates an optimized protocol for applying super-resolution imaging to intact flat-mounted RPE tissue while preserving native cellular morphology and tissue organization. By extending SMLM beyond isolated cell cultures to whole-mount RPE tissue, this work establishes an experimental framework for future studies to characterize subcellular changes associated with AMD and other retinal diseases at the nanoscale.

## 6. Acknowledgements

This work was supported in part by the following National Institutes of Health grants: R01GM140478, R01GM143397, T32GM142604, and U54CA268084. The authors also thank Weiyan Zhou and Meng Tao for fruitful discussions.

