## Supplementary Figures S1-S3 for "Super-resolution imaging of flat-mounted whole mouse retinal pigment epithelium using single-molecule localization microscopy"

I. **Supplementary Figures**

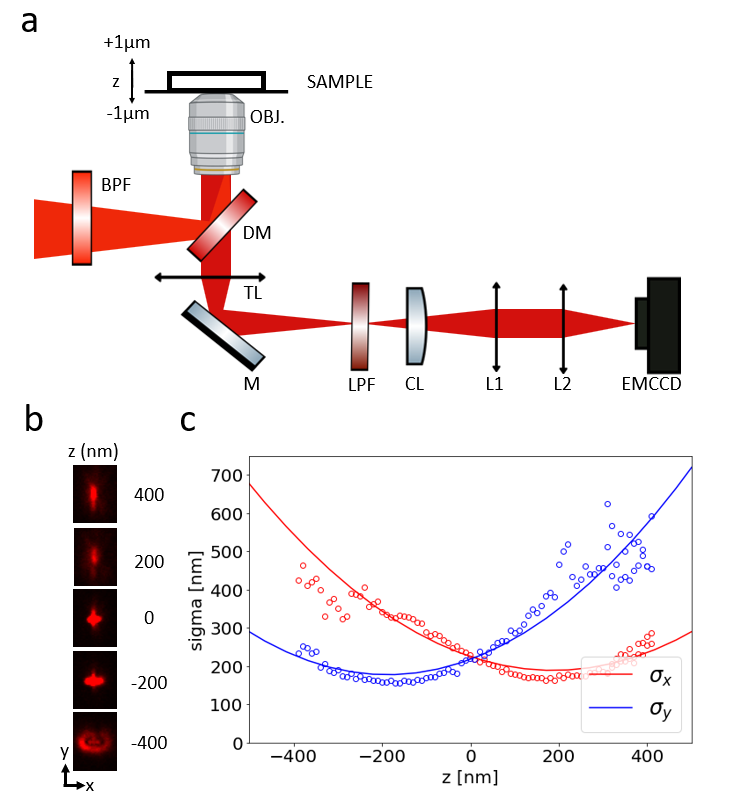

Figure S1: 3D SMLM can be achieved when (a) light passes through a band-pass filter (BPF), is reflected by a dichroic mirror (DM) through the objective lens which excites the sample with the resultant fluorescent signal then being sent back through the objective lens to a telescoping lens (TL) and mirror where it then passes through a long-pass filter (LPF), arriving at the cylindrical lens (CL) followed by two lenses (L1, L2) to reach the EMCCD; (b) the introduction of the cylindrical lens into the imaging path to vary the ellipticity and orientation of the PSF by its z position; (c) the calibration curve for axial localization showing the estimated sigmas of the PSF in the x- and y-directions at different depths.

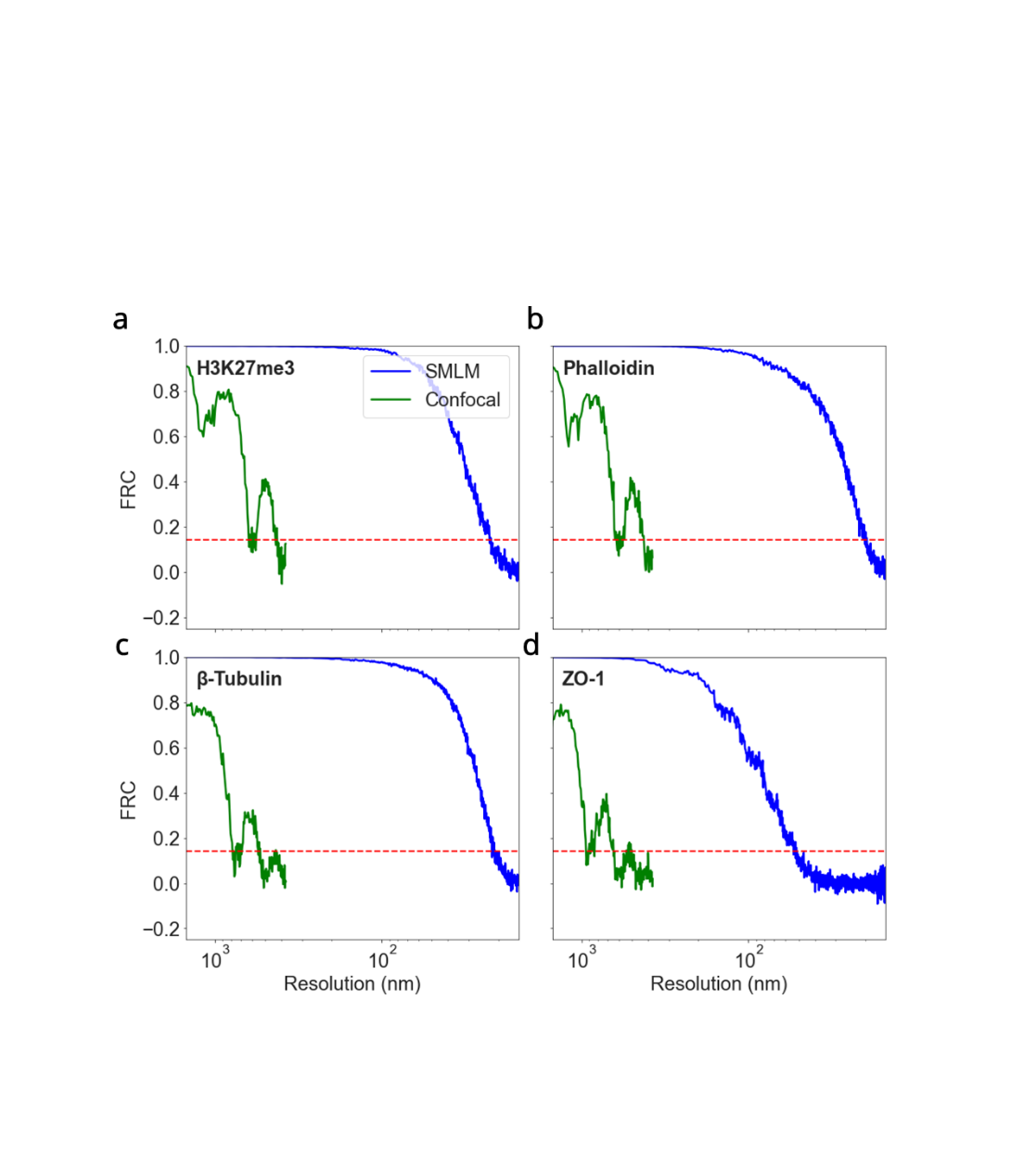

Figure S2: FRC analyses co compare confocal and SMLM images of (a) H3K27me3, (b) phalloidin, (c) β-Tubulin, (d) ZO-1, each using the same FOV to show how SMLM achieves a higher spatial resolution compared to its confocal equivalent at a 1/7 FRC cutoff point.

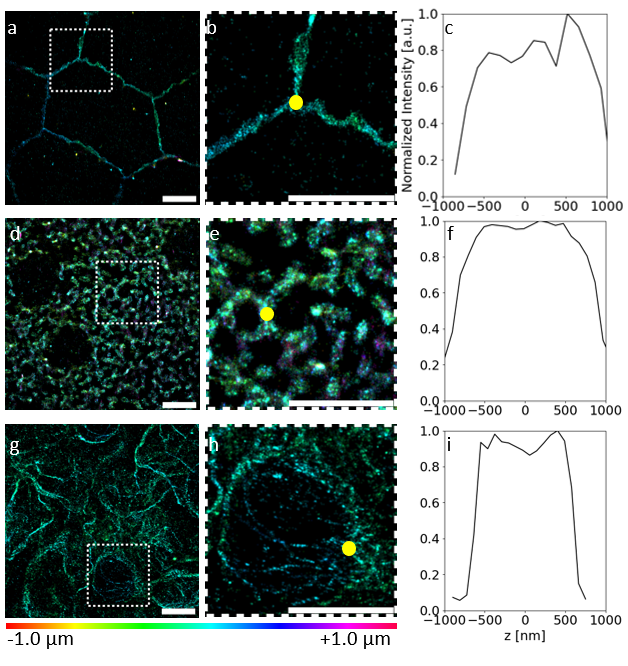

Figure S3: Pseudo-colored 3D SMLM images of RPE cells stained with (a) ZO-1, with (b) a magnified view to visualize the nanoscale structures along with (c) depth profile of the position highlighted in panel (b); this is repeated for (d-f) TOMM20 and (g-i) β-Tubulin, respectively to calculate the resultant depth profiles, color bar denoting z-position; scale bars 5 µm.
